# Multiscale sensing and synchronization with excitable mechanochemical waves

**DOI:** 10.64898/2026.12.08.772247

**Authors:** Corey Herr, John T. Fourkas, Igor Aranson, Wolfgang Losert

## Abstract

An understanding of cell migration is pivotal for gaining deeper insights into biological processes such as morphogenesis, wound healing, tumor growth, and metastasis. To perform these and other complex functions, migratory cells take advantage of multiple dynamic phenotypes and behavioral switches, such as the epithelial–mesenchymal transition and embryogenesis. Contemporary computational approaches for studying emergent, tissue-scale properties often approximate the cytoskeletal dynamics that drives cell migration with simplified physical interaction forces that do not capture the cytoskeleton’s ability to exhibit spontaneous activity, which is enabled by its excitable character. Here, we present a multicellular phase-field model that incorporates a previously validated, stochastic activator–inhibitor system, known as a cell excitable network, to represent the dynamics of the actin cytoskeleton that drives tissue motility during cell migration. This excitable-system phase-field model spans a range of length scales, allowing us to investigate the connections among intracellular processes, cellular interactions, long-distance wave propagation, and information exchange. We demonstrate that excitable intracellular mechanics, along with local physical interactions, can lead to emergent synchronization and sensing of the shape of the large-scale environment. Our results indicate that local physical interactions alone are sufficient to promote long-range, tissue-scale sensing, which is pivotal for understanding biological functions and life-threatening pathologies.

---

Cell and tissue motility have been studied extensively from a broad range of interdisciplinary perspectives, including through the lenses of biomechanics, organ engineering, active matter, and non-equilibrium physics [1–5]. From the last perspective, individual and collective cell migration have been studied as self-organized, out-of-equilibrium biomechanical phenomena powered by a sophisticated network of metabolic reactions [5, 6]. At the single-cell scale, non-equilibrium character is notable in the dynamics of actin polymerization and depolymerization, which can be considered to be an excitable system with emergent behavior that includes mechanochemical waves, shape oscillations, and motility [7–9]. These local actin oscillations occur within a cell on a time scale on the order of minutes [10]. However, typical tissue-scale models omit the excitable character of cell motility, instead representing motile forces with simplified mechanical terms that capture only part of the emergent, tissue-scale behavior [11]. Here we integrate a subcellular, excitable-systems model of cytoskeleton dynamics with a multicellular phase-field model of cell motility. The combined model reveals the importance of the excitable-systems character of the cytoskeleton as a multiscale sensor of the environment and a driver of collective motility.

One impetus for including intracellular excitability in a tissue-scale model is the fact that mechanical oscillations and propagating waves that occur on multiple time and length scales are often observed in biological systems [12]. Tissues undergo coordinated contraction and expansion on time scales of minutes [13–15]. Mechanical waves also propagate through tissues during processes such as wound healing and tissue expansion [16–19].

A variety of computational approaches have been devised to explore these complex tissue and cell-population dynamics, including vertex [20–22], agent-based, [23], and phase-field models [24, 25]. Such deterministic, physics-based models have been successful in capturing different individual and population-level behaviors, including the unjamming transition and the expansion of cell populations over time. Phase-field approaches capture extracellular forces – such as friction, adhesion, and repulsion – in a realistic manner, but often by employing deterministic, active polar gel models or coarse-grained polarization machinery [26–29] without considering the intracellular processes that generate the forces driving motility. Therefore, the link between tissue-scale mechanics, such as waves, and cell-scale excitability cannot be investigated in such models.

In living cells, migratory motion is driven by internal cytoskeletal dynamics, particularly that of the actin network. *In vivo*, actin dynamics depends on a complex network of regulatory proteins that are well-described by an excitable-systems formulation [30]. *In silico*, actin dynamics has been modeled in a wide range of cells using coupled activator–inhibitor networks that operate as excitable systems characterized by traveling waves and oscillations [30–38]. These intracellular mechanochemical waves generate protrusive and contractile forces. The excitable-system oscillations and waves are generated in individual cells, but in this study we highlight the impact of these oscillations on confluent tissue. Intracellular excitability not only generates waves and oscillations, but is also affected by the changes in cell shape generated by the push and pull of neighboring cells; in other words, the excitability of a cell is sensitive to mechanical interactions with its neighbors. We explore the extent to which these contact interactions both enable the propagation of mechanical signals throughout a tissue and control the emergence of population-scale oscillations and the propagation of mechanical waves.

Prior phase-field models have integrated variations of excitable networks into single-cell systems, producing behavior that is consistent with cell motion being driven by actin polymerization [39, 40]. However, to our knowledge, there is no such model of collective behavior driven by two-dimensional, excitable dynamics. Here, we incorporate internal cytoskeletal dynamics into a multicellular phase-field model. We demonstrate that collective behavior can emerge from physical contacts among excitable cells and does not require the exchange of chemical signals. This collective behavior is manifested as traveling, tissue-scale mechanical waves and cell synchronization, and is robust in the presence of noise and fluctuations in individual cell properties. The time scales and length scales of the dynamics are consistent with a wide range of experimental findings, from actomyosin contraction in embryogenesis [13, 14, 41] to collective rotations of sheets of epithelial cells [42, 43].

Our results reveal that intracellular signaling and mechanical feedback provide a potential mechanism for information propagation and multiscale emergent sensing in tissues. Local actin dynamics responds to the immediate cellular environment, and emergent mechanical waves can propagate this information over distances of many cell diameters, thereby mediating cellular synchronization. This mechanochemical framework provides new insights into how cells collectively interpret and respond to both local and non-local environmental cues.

## I. RESULTS

We employed a two-dimensional multicellular phase-field model coupled to an excitable system to simulate cellular dynamics. Each cell is represented by its phase field *ϕ_i_*, which takes the value 0 outside the cell, 1 inside the cell, and varies continuously across the cell membrane. Each phase field *ϕ_i_* is coupled to the excitable system described by the reaction-diffusion equations for the evolution of the corresponding activator and inhibitor fields. The model is described as follows:

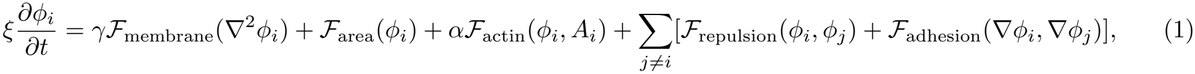

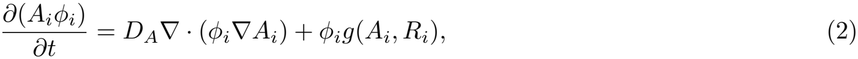

and

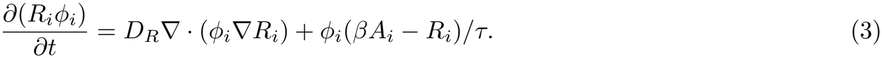

A combination of two key features makes our model unique. First, cell motion is driven by a mechanochemical excitable system, in accordance with experimental findings [8, 30, 31]. Second, the model allows us to follow the collective motion of thousands of cells over time scales that are over 1000 times longer than subcellular dynamics.

Each cell *i* has three dynamical fields: the membrane field *ϕ_i_*, the activator field *A_i_*, and the inhibitor field *R_i_*. The value *ϕ_i_* = 0.5 represents the boundary of the cell, with values of *ϕ_i_* greater than 0.5 representing the interior of the cell (see Supplementary Fig. S1). The physical forces governing the cell membrane dynamics are the membrane tension (*γ F*_membrane_, where *γ* is the surface tension), conservation of area (*F*_area_), the actin driving force (*α F*_actin_, where *α* is the membrane–activator coupling strength), cell–cell repulsion (*F*_repulsion_), and cell–cell adhesion (*F*_adhesion_). Two parameters on which we focus closely here are *γ* and *α*.

The excitable system that drives cell-shape changes and motion in our model consists of two key components: an activator with concentration *A* and an inhibitor with concentration *R*. The activator and inhibitor are both restricted to remain within the cells. In our formulation, the activator *A* represents concentrations of generic upstream regulators of F-actin, such as the Ras and Rap proteins [44–46]. In contrast, the inhibitor *R* represents concentrations of generic inhibitory proteins, such as coronin [36], that inhibit actin polymerization. Excitable dynamics creates traveling activator waves that are arrested after propagating over a characteristic length-scale, after which the inhibitor concentration catches up. See Methods for a full description of the model terms.

In the framework of our model, a single cell can exhibit three motion phenotypes: stationary, locally exploratory, and ballistic (see Supplementary Fig. S2). The stationary state may exhibit oscillations and local protrusions, but has a zero average center-of-mass velocity (*v*_c.o.m._). The locally exploratory state has larger-scale protrusions and a nonzero average *v*_c.o.m._. The ballistic regime exhibits persistent cell polarization and a considerably higher *v*_c.o.m._ than does the locally exploratory state.

Distinct collective dynamics emerges when multiple cells are seeded simultaneously in close proximity. For confluent tissues in circular confinement, we observe the onset of synchronization of subcellular excitable systems (Fig. 1a,d). The activator motion synchronizes, and the cells all move in the same direction. In free space, collective contraction and expansion arise if cell–cell adhesion is present (Fig. 1b,e). To test whether these mechanical waves are affected by the global geometry, we placed cells in a square confining region. In this situation, we observed mechanical plane waves (Fig. 1c,f). See Supplementary Videos 1-3 for representative examples of synchronization, pulsating states, and square confinement, respectively.

**FIG 1.**
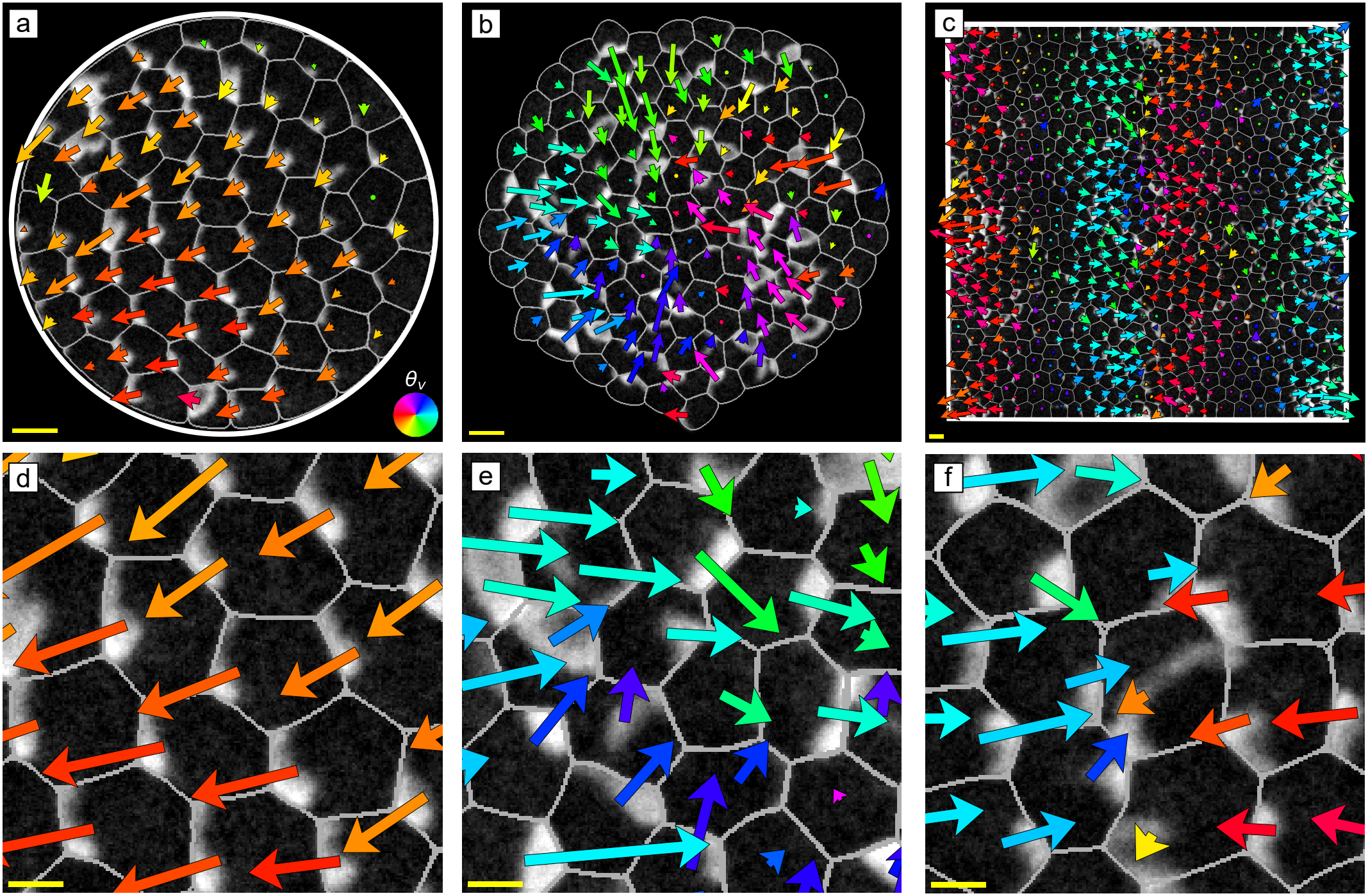
Multicellular phase-field model with excitable waves. Individual cells are represented by the phase-field order parameter *ϕ_i_*. For visualization purposes, the membrane, where *ϕ_i_*= 0.5, is denoted as a gray line, and the activator *A* is denoted as a grayscale overlay. The arrows are the velocity of the center-of-mass (*v*_c.o.m._), and the arrow color denotes *θ_v_*, the angle of *v*_c.o.m._ with respect to the horizontal axis. Confinement, if present, is indicated by a bold white line. The upper panels show the full simulation domain, and the lower panels depict zoomed-in regions. **a,d** In circular confinement, cells synchronize their motion. **b,e** In free space with high adhesion, cells pulsate spontaneously in the radial direction. We display a snapshot at which all of the cells are contracting towards the center of the tissue. **c,f** In square confinement, the cells exhibit standing linear mechanical waves. This observation is supported by the banded structure of the polarization, which is indicated by *v*_c.o.m._ pointing in opposing directions in adjacent bands. The scale bars are 10 *µ*m in **a-c** and 5 *µ*m in **d-f**

### A. Emergent synchronization and collective pulsations

We first studied 64 interacting excitable cells. To enable continuous steric cell interactions, we implemented a confinement protocol. For circular confinement, we introduced an auxiliary phase field for the confining wall:

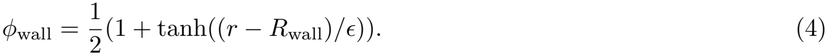

There is evidence that cell–wall adhesion can affect how cells escape from an adhesive cluster [47]; however, we chose, for simplicity, not to include this type of adhesion.

Confined cells with excitable dynamics exhibit spontaneous, emergent phase synchronization (Fig. 1a,d). Synchronization has been suggested to be necessary for the onset of collective motion in tissues and other forms of active matter [11, 48–51]. Individual cells in our model exhibit oscillating spiral waves of excitability that mimic the actin waves observed in many cell types [10, 32, 37, 52], similar to what has been observed in prior phase-field models[40]. All of our simulations were conducted with a uniform distribution of cell radii ranging from 4.5 to 6 *µ*m, allowing us to assess the robustness of the observed effects to differing cell shapes. Because the natural oscillatory frequency decreases with increasing cell size (see Supplementary Figure S3), the reproducibility of the observed phenomena suggests that phase synchronization is not merely a rotation at the natural frequency of the excitable system. Moreover, synchronization occurs in the parameter range in which we observe locally exploratory, motile cells, as opposed to stationary cells. Confinement stabilizes a rotating, spiral-wave state that, in the absence of confinement, would only be transient.

We created a collectively moving cluster of cells without confinement by increasing the adhesive forces between cells. In such clusters, we observe self-localized collective pulsing states (Fig. 1b,e). When using biologically relevant excitable-dynamics parameters, our system exhibits a 2-min pulsation period that is consistent with *in vivo* observations of collective actomyosin oscillations during embryogenesis [13, 14, 41].

To investigate the synchronization phenomenon quantitatively, we created a phase diagram by varying two key drivers of intercellular interactions: the packing fraction, *f*, and the adhesion strength, *m*_adh_ (Fig. 2a). For convenience, we defined the polarization of a given cell *i*, **p***_i_* = **A***_i,c.o.m._* −**r***_i,c.o.m._*, as the vector that points from the c.o.m. of the cell (measured using the phase field *ϕ*) to the c.o.m. of the activator in the cell. We characterized the cell synchronization using the local Kuramoto order parameter *R*_local_ (see Methods), which gives the alignment of a cell’s polarization vector with those of the surrounding cells. Four distinct synchronization states arose: complete synchronization (Fig. 2b), traveling waves of expansion (Fig. 2c), pulsating clusters (Fig. 2d), and chaotic motion. As the packing fraction *f* is increased at a fixed adhesion strength of 10 pN · *µ*m, the system transitions from chaotic motion to traveling contraction waves and finally becomes synchronized. Local synchronization is observed in many physical systems [53], and our model is consistent with the expectation that higher intercellular forces lead to greater local synchronization. System-scale synchronization occurred for all cell sizes examined (Fig. S3), and the natural frequency of the cell oscillations did not have a substantial cell-size dependence, only increasing by 0.5% for an area increase of 95%, indicating that the oscillations are governed by the excitable-system parameters, rather than by mechanical properties.

**FIG 2.**
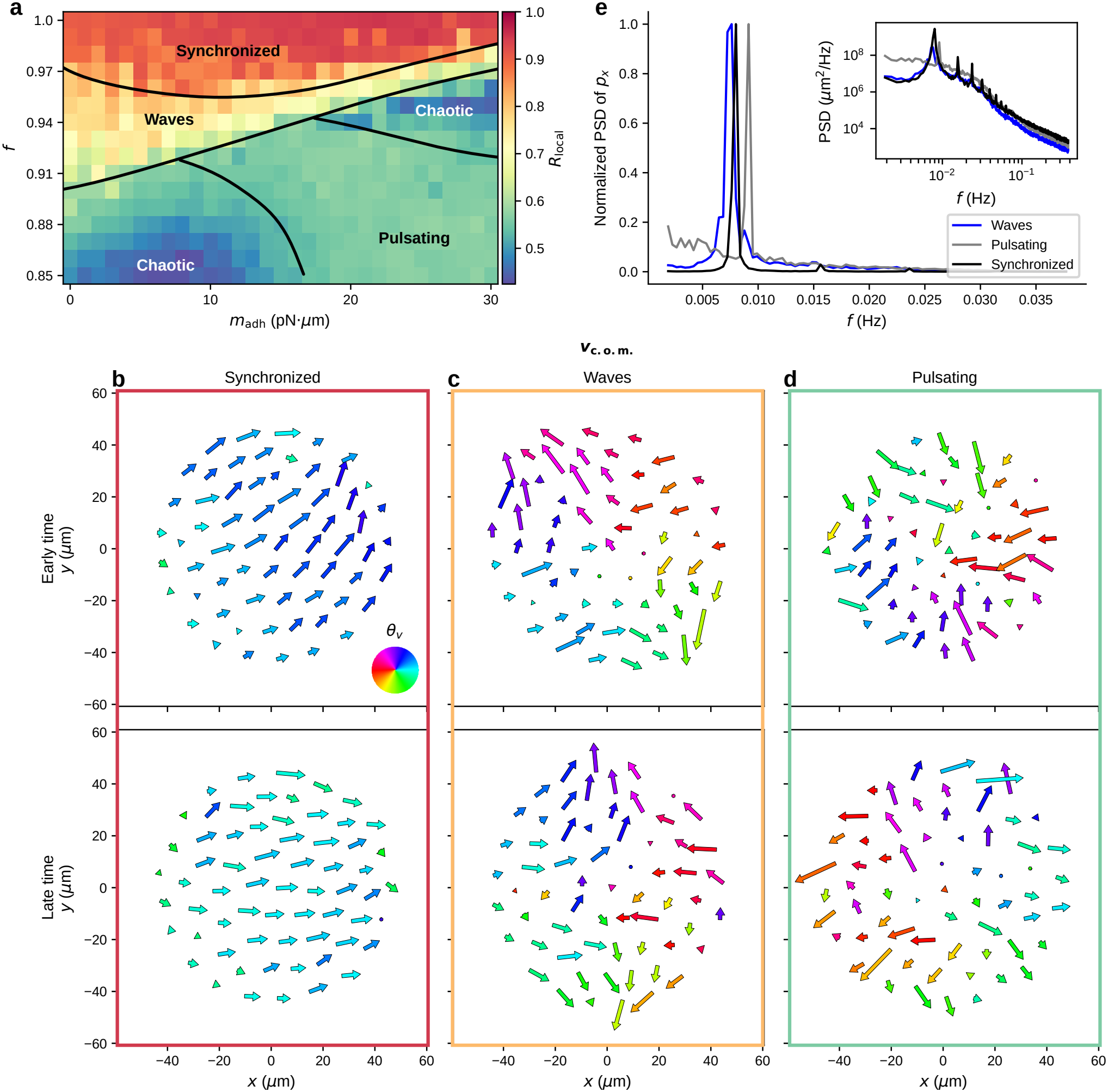
Collective synchronized behavior in circular confinement is dependent on intercellular forces. **a** A phase diagram showing the local Kuramoto order parameter (*R*_local_), as a function of the adhesive strength *m*_adh_ and the packing fraction *f*. The black lines are visual indicators of the phase boundaries between states. **b-d** Representative vector plots of *v*_c.o.m._ for the different behaviors. **b** In the globally synchronized state, the vectors rotate together. **c** In the wave state, the associated expansions and contractions also rotate. **d** In the pulsating state, cells alternate between contraction and expansion. **e** The average PSD (Eq. 5) of *p_x_*, the *x* component of the polarization, for the synchronized, wave, and pulsating states. Each spectrum is normalized such that its peak value is 1 (inset: log-log plot of the same three spectra without normalization). Compared with the synchronized state, the pulsating state exhibits a higher fundamental frequency and elevated broadband noise levels. The synchronized state exhibits somewhat stronger high harmonics.

We used the average power spectral density (PSD),

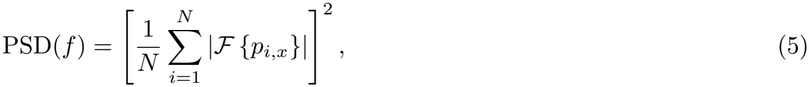

where *F* denotes the discrete Fourier transform and *p_i,x_* is the *x* component of the polarization of cell *i*, to explore the differences in frequency distributions for the different states (Fig. 2e). The transform is taken over the final three quarters of each simulation, so that the initial transient is excluded. In the phase-synchronized state, there is little spectral content below the natural fundamental frequency. Higher harmonics of the fundamental frequency are also present. The pulsating state has low-frequency content and a less dominant peak near the natural fundamental frequency as compared to the phase-synchronized state. The fundamental peak for the wave state is broader than those in the other two states. All of the PSDs exhibit a tail that corresponds roughly to brown noise.

### B. Mechanical wave patterns are determined by the system geometry

Mechanical waves have been observed in a variety of tissues [16, 17, 49, 54, 55], yet the underlying role of these waves remains unclear. We therefore first studied mechanical waves propagating throughout a cell population (Fig. 3a, Supplementary Video 4) in free, adhesive clusters. There are no chemical interactions among the cells in our model, so the only mechanism that can sustain waves is mechanical, cell–cell interactions (adhesion and steric repulsion).

**FIG 3.**
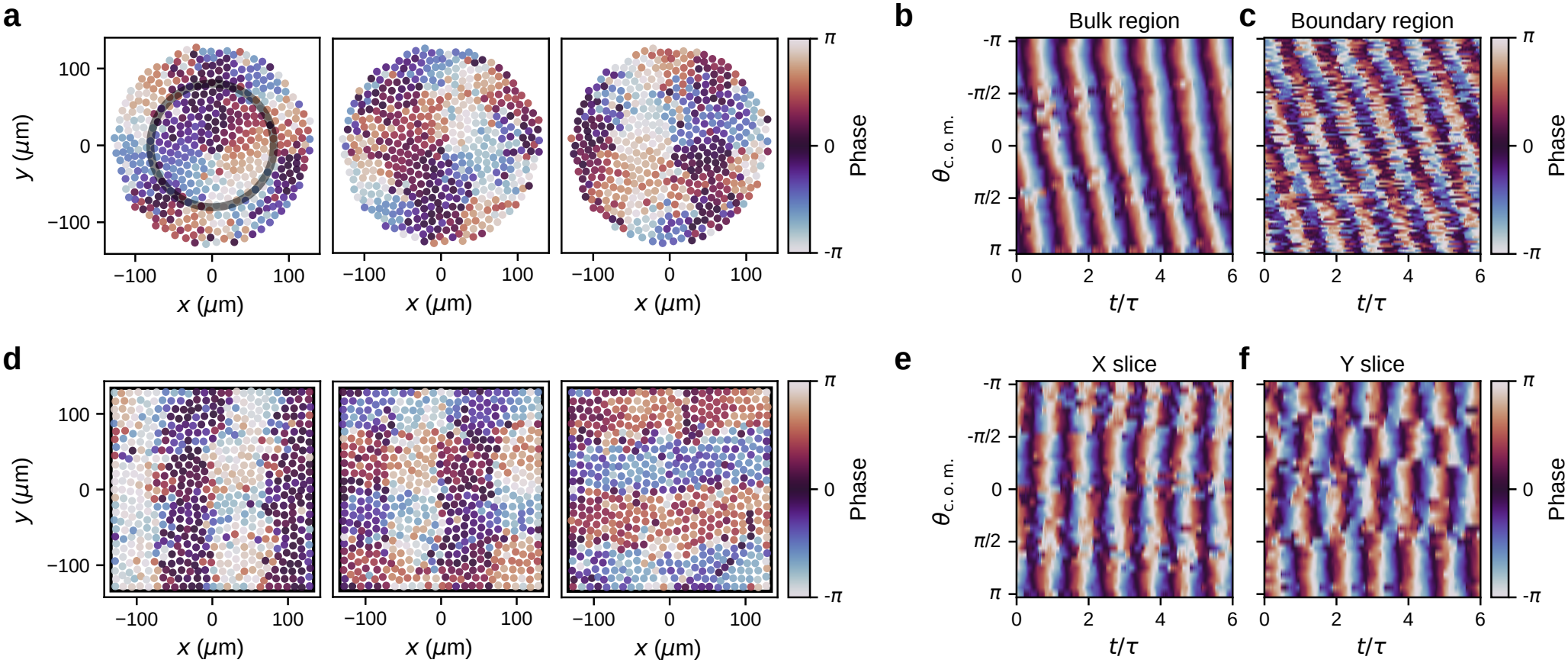
Mechanical-wave patterns are determined by system geometry. **a** Snapshots of the phase of individual cells show two different traveling waves, one in the center and one at the boundary. The gray circle in the first snapshot marks the transition between the bulk and the boundary regions, which occurs at a radius of 80 *µ*m (Fig. 4a). **b,c** Kymographs of the activator phase vs the angular c.o.m. position, *θ*_c.o.m._, for the center region (**b**, at a radius of 40 *µ*m) and the boundary region (**c**, at a radius of 120 *µ*m) of the system, which lie on either side of that transition. Time is given in units of the natural oscillation period *τ* of a single cell. Both sections of the cell sheet exhibit CCW mechanical phase waves. **d** Snapshots of the cell phase in square confinement, the wall of which is denoted by the black square, reveal the existence of standing phase waves. **e,f** Kymographs of the activator phase vs c.o.m. position in square confinement for an *x*-slice (**e**) and a *y*-slice (**f**).

In free space at high adhesion, two distinct types of traveling mechanical waves occur (Supplementary Video 5). These waves are most readily visualized as traveling rotations in the polarization phase. In this particular instance, in the center of the tissue, there is a counterclockwise (CCW) rotating wave. The system can also exhibit clockwise (CW) rotating waves in the same parameter regime. *A*_c.o.m._ also follows a smooth CCW trajectory in this particular example (Supplementary Fig. S4), forming a traveling mechanical phase wave that propagates with a period that is approximately equal to the natural period of the individual cell oscillations (Fig. 3b).

Different dynamics occurs at the tissue boundary. *A*_c.o.m._ no longer traces a smooth periodic orbit, instead following a noisy, closed trajectory. Contrary to what occurs in the bulk of the sheet, the activator in the boundary cells in this particular example, *A*_c.o.m._ oscillates in the CW direction (Supplementary Fig. S4). Despite this local reversal, the overall phase wave still travels in a CCW manner (Fig. 3c).

Mechanical waves also occur in other geometries (Fig. 3d). In square confinement, the mechanical waves exhibit a standing-wave pattern (Supplementary Video 6). Kymographs of phase along *x* and *y* slices of the system (Fig. 3e-f) reveal standing waves. Multinodal mechanical waves of this type have been observed experimentally in epithelial monolayers confined to quasi-one-dimensional geometries [56]. Adjacent antinodes of the standing wave exhibit phase rotations in opposite senses, with neighboring regions alternating between CW and CCW rotation. This alternating pattern was persistent over the full, 8-h duration of the simulation.

The spatial pattern of oscillations is determined by the system geometry. In a free circular cluster, the transition boundary between opposite-frequency oscillators is also circular (Fig. 4a-b). In square confinement, the transition boundary is square (Fig. 4c-d). Our model thus exhibits a shift from uniform to multinodal wave patterns depending on the confining geometry. Transitions of this type have also been observed experimentally in epithelial monolayers confined to quasi-one-dimensional geometries [56]. These observations suggest that mechanical-wave patterns encode position-dependent mechanochemical information. Because the intracellular excitable system is attuned to local mechanical cues, and because cell-scale mechanochemical waves are known to influence cell mechanics and gene expression, these position-dependent patterns provide a potential mechanism through which cells can distinguish their location within a tissue. The space between the bulk and the boundary features pulsing cells, as opposed to rotating cells, resulting in distinct intercellular forces and, consequently, different dynamics near the boundary.

**FIG 4.**
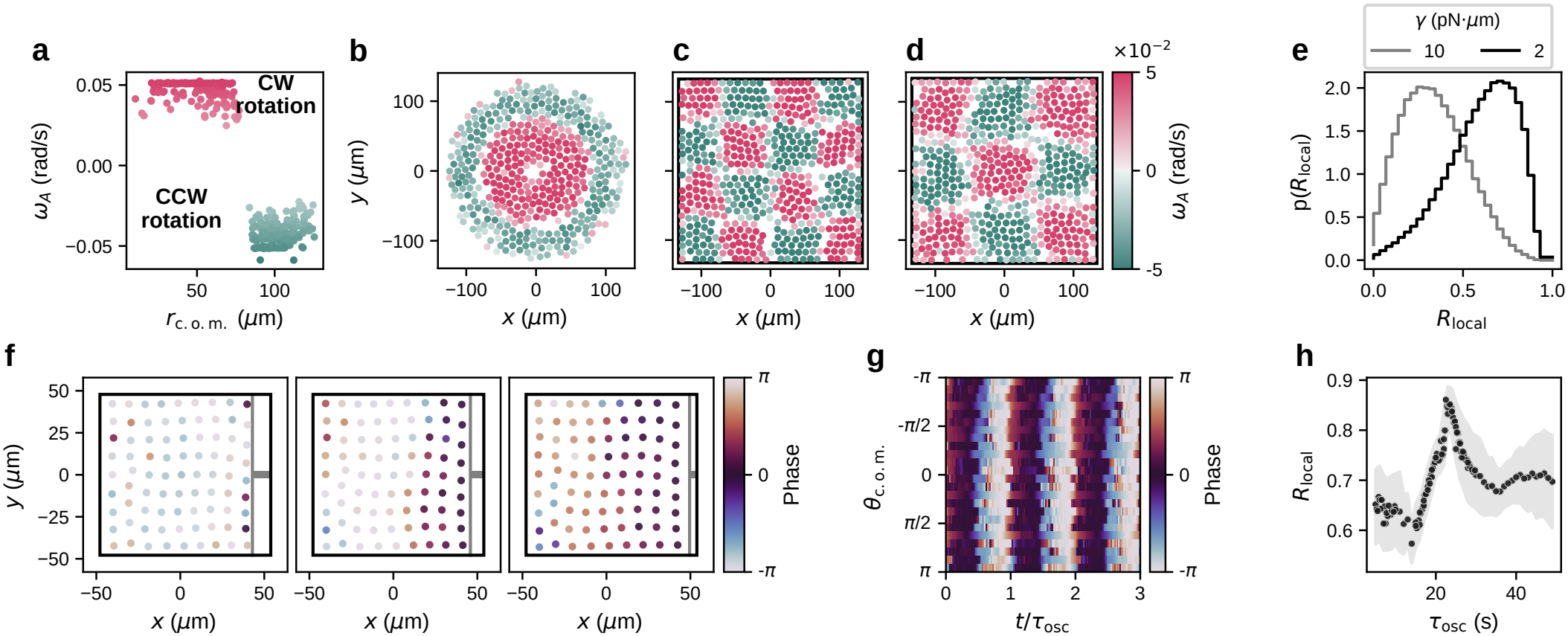
Activator oscillation depends on cell position and can be entrained by periodic driving force. **a** The cell-oscillation frequency, *ω_A_*, as a function of the c.o.m. position in Fig. 3a. The frequency depends on the position of each cell. **b** The separation between the boundary and the bulk is circularly symmetric for cells in circular clusters in free space. **c-d** Square oscillation patterns. The membrane tension *γ* influences the size of the geometry-sensing patterns. **c** For *γ* = 2.0 pN · *µ*m (corresponding to the snapshots in Fig. 3d) there are five nodes. **d** For *γ* = 2.25 pN · *µ*m there are four nodes. **e** Probability distributions of *R*_local_ for different membrane tensions. For *γ* = 2 pN · *µ*m, the distribution of synchronization is right-skewed, with the average synchronization falling 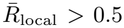 *>* 0.5, whereas for *γ* = 10 pN · *µ*m, the distribution of synchronization is left-skewed. **f** Snapshots of the cell phase when mechanical waves with period *τ*_osc_ = 25 s are imposed externally. The black border indicates global confinement, and the gray line represents periodic compression. **g** The time dependence of an *x*-slice of the simulation in **f**, with time normalized by *τ*_osc_, shows that the cells synchronize to the frequency of the imposed mechanical wave. **h** Average local Kuramoto order parameter as a function of the external driving period. The average value is plotted as points, and the standard deviation is denoted by the gray area. Variation of the oscillatory period of the driving mechanical force reveals a peak in the synchronization at a resonance period close to the natural oscillation period of a single cell.

We further confirmed that these waves are mechanical by examining how the wave properties responded to changes in mechanical parameters. For a membrane tension of *γ* = 2.0 pN · *µ*m, a standing wave with five nodes arises (Fig. 4c). When the membrane tension is increased to *γ* = 2.25 pN · *µ*m, the standing wave has only four nodes (Fig. 4d). Thus, the physical properties of the cells influence how the cells sense the geometry of the confining region.

To study how the propagation of waves is influenced by the mechanical coupling among cells, we changed the membrane tension. As the tension increases, the cells are still able to exert physical forces and to move. Figure 4e illustrates how the system supports high-synchronization states at *γ* = 2.0 pN·*µ*m and low-synchronization states at *γ* = 10.0 pN·*µ*m.

We next used an oscillating wall of the square confinement to apply a driving force with a period of *τ*_osc_ and an amplitude of half of the average cell radius. We chose the values *γ* = 8.0 pN · *µ*m and *m*_adh_ = 30 pN ·*µ*m, such that there was no synchronization in the absence of the external force. When the force was added, the cells exhibited mechanical waves and synchronization (Fig. 4f-g, Supplementary Video 7). The multicellular system further exhibited resonance under these conditions (Fig. 4h). For driving periods below the resonance frequency, the cells were not able to synchronize. For longer driving periods, the cells synchronize whenever the wall is moving inward. These results show that mechanical waves are a crucial factor in mechanochemical synchronization. Supplementary Videos 8 and 9 show results at below-resonant periods and under resonant conditions, respectively.

### C. System-scale rotations

It is known that sheets of epithelial cells in confinement can exhibit collective rotation [42, 43]. Above, we considered only non-motile, confluent tissues. Our model can also reproduce epithelial rotations in the fluid-like tissue state [57] when we reduce the substrate friction *ξ*. At low enough *ξ*, both motile and flowing states can exist, depending on the cellular forcing.

We varied the actin pushing strength, *α*, and the adhesive strength, *m*_adh_, to explore the transition from a jammed state to a motile state. There are two motile states observed in the phase diagram in Fig.5a. The first is a chaotic-like state that arises at low values of *R*_local_ ≈0.5, and the second is a collectively rotating state that occurs at values of *R*_local_ *>* 0.8 (see Supplementary Video 10,11). These states arise reproducibly despite the use of random initial conditions. Cells in the chaotic motile regime exhibit non-zero displacement but random polarization (Fig. 5b). In the rotating state, the polarizations of cells organize to drive collective rotation (Fig. 5c). The PSDs of the *x* components of the polarization (Fig. 5d) show that the rotating state has a sharp power spectrum that corresponds to the rotational frequency, the jammed state has a narrow peak at higher frequency, and the chaotic motile state has a broad peak with a brown-noise tail. Inspection of selected trajectories of the chaotic motile state (Fig. 5e) indicates that the cells remain relatively localized while displaying local random-walk behavior.

**FIG 5.**
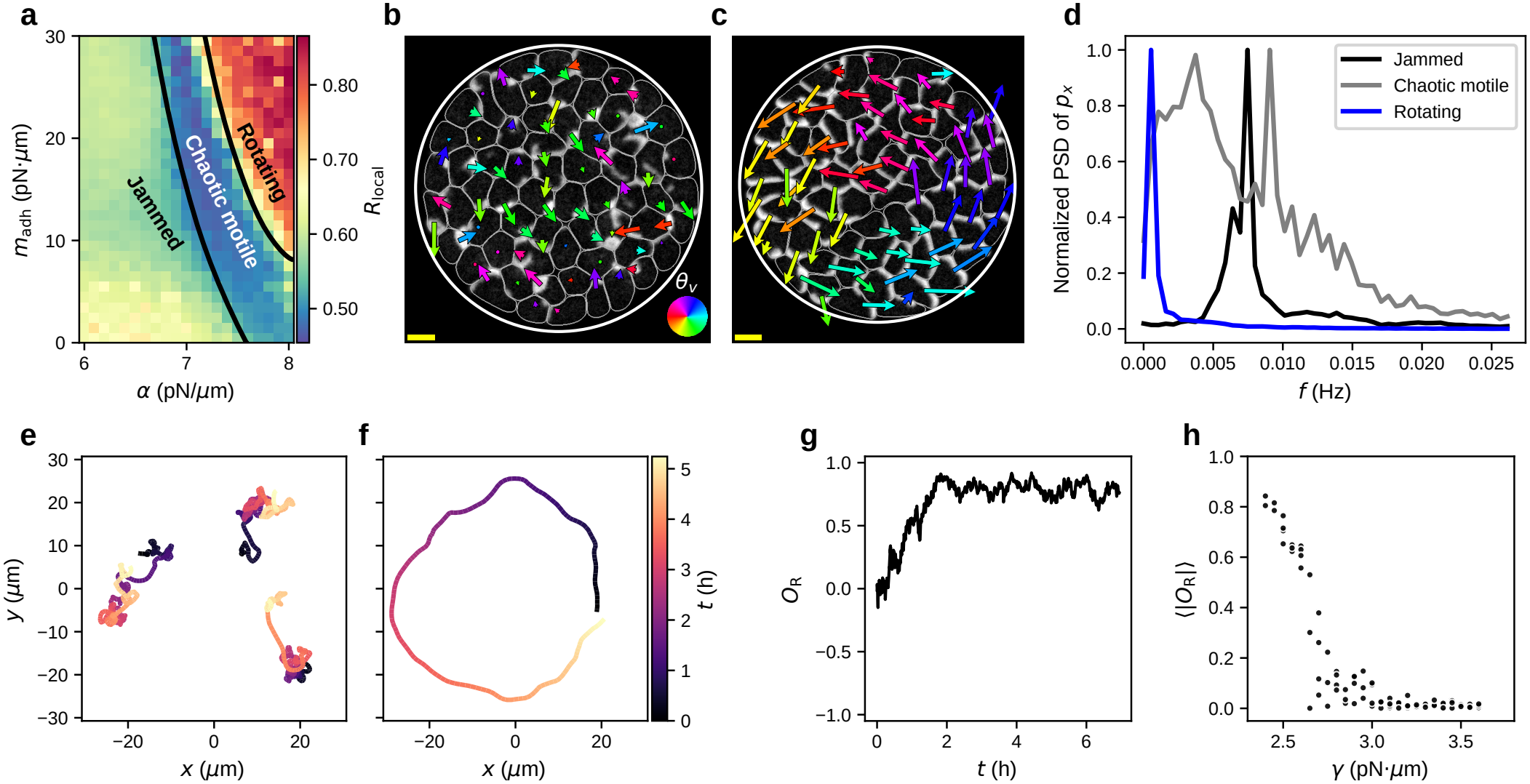
Collective rotations in circular confinement. Confined cells with *f* = 0.85 and *ξ* = 4.0 pN ·s/*µ*m^2^ exhibit collective rotations. **a** A phase diagram of *R*_local_ as a function of *α* and *m*_adh_ reveals the transitions from a jammed to a chaotic to a collectively rotating state. The synchronization decreases in going from the jammed to the motile chaotic state, and then increases upon the transition to the collectively rotating state. **b,c** Snapshots illustrating (**b**) the chaotic motile state and (**c**) the collectively rotating state. The scale bars are 10 *µ*m. **d** Normalized PSD of *p_x_* for the jammed, chaotic motile, and rotating states. **e** Trajectories of representative cells in the chaotic motile state, colored by time. **f** The trajectory of a representative cell from **c** shows that the period of the global rotation is ≈ 5 h. **g** The time dependence of the order parameter. Collective motion emerges after 2 h. **h** ⟨|*O*_R_|⟩ as a function of *γ*. Removal of mechanical interactions suppresses collective rotations.

The time required for a full rotation is on the order of 5 h (Fig. 5f). This time scale is in agreement with experimental results showing that, for an experimental system of comparable size, the period of collective epithelial rotations in confinement is in the range of 5 to 8 h [26, 55]. To characterize the collective rotations, we calculated the rotational order parameter *O*_R_ (see Methods). When *O*_R_ = ±1, the cells move collectively in the same direction around the circle. The collective motion emerged at 2 h after initialization, which is when the order parameter reached its plateau value of approximately 0.85 (Fig. 5g).

We suppressed mechanical waves involving cell deformation or motion by increasing *γ* from 2.4 pN · *µ*m to 3.7 pN · *µ*m. Figure 5h shows that the time-averaged magnitude of the rotational order parameter, ⟨|*O*_R_|⟩, approaches 0 as *γ* is increased. We use the magnitude of *O*_R_ because the direction of rotation is random and would otherwise cancel out in ⟨*O*_R_⟩. When the ability for cells to interact with each other mechanically is reduced, there are no longer any collective rotations. This result indicates that mechanical waves facilitate the synchronization necessary for the onset of global rotation.

### D. Mechanical interactions promote cluster elongation on nanoridges

Nanotopography has been shown to be able to affect actin dynamics on a variety of distance scales [52, 58, 59]. In our prior work, a 3D phase-field model [60] captured cell dynamics on nanotopography by modeling the physical shape change of the boundary; that work included a simplified model of the intracellular drivers of motion. Here, we instead study how realistic actin waves drive cell guidance on nanotopography, using our 2D model to enable collective motion analysis.

Previous research has suggested that nanoridges modify the actin excitable system by increasing the activation threshold on top of the nanoridges [61]. We used this concept to develop a 2D model of contact guidance. In this model, nanoridges decrease the value of the excitability parameter *a*_3_. We used a square-wave profile for the excitability parameter (Eq. 10), as shown in Fig. 6a, to replicate the sharp edges of nanoridges [59]. This pattern increases the activation threshold at the ridge peaks, causing activator waves to nucleate preferentially in the valleys and to travel along the direction of the nanoridges (Fig. 6b).

**FIG 6.**
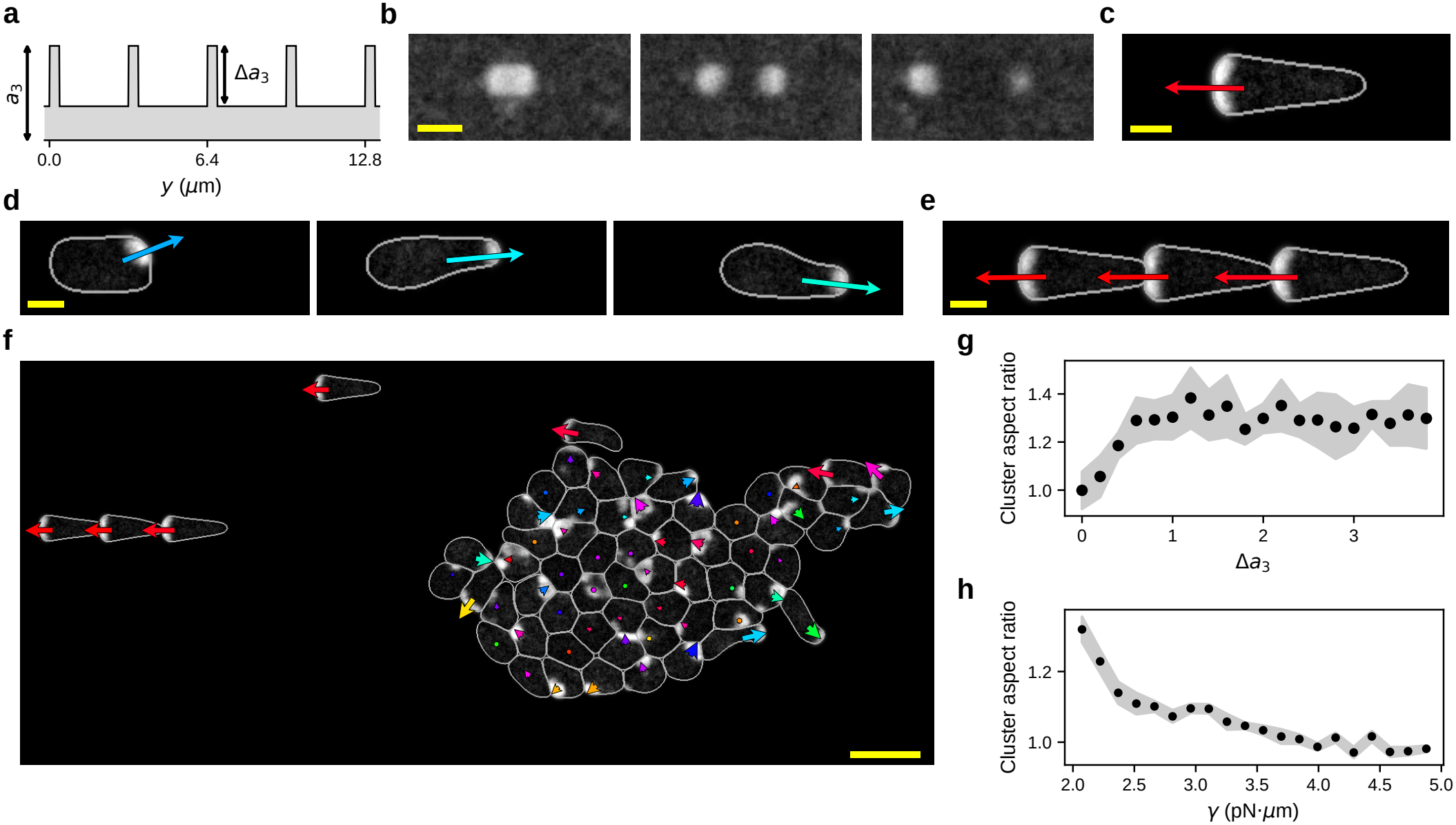
Excitable systems sense subcellular topography. **a** The spatial profile of the nanoridges, which modifies the excitability parameter *a*_3_ via Eq. 10. The nanoridges are modeled as spatially periodic variations in the value of the activation rate *a*_3_ = *a*_3,0_ + Δ*a*_3_. **b** In this situation, activator waves are biased to move preferentially on top of nanoridges, as opposed to between the nanoridges. **c,d** Snapshots of the motion of individual cells on nanoridges. Cells on nanoridges exhibit two dominant motion phenotypes, stable locomotion (**c**) and oscillating protrusions (**d**). **e** Groups of cells on nanoridges form long, adhesive chains. **f** Larger groups of cells form a cluster that is elongated along the ridge direction. **g** The mean cluster aspect ratio (the width of the cluster divided by the height of the cluster) as a function of Δ*a*_3_. The larger the value of Δ*a*_3_, the more the cluster elongates. **h** When *γ* ≈ 3.7 pN · *µ*m, suppressing intercellular mechanical interactions, the cluster stops reacting to the nanoridges. For plots with error bars, the means for three trials are plotted as points, and the standard deviation is the shaded region. The scale bars are 5 *µ*m for **b-e** and 20 *µ*m for **f**.

There are two dominant motion phenotypes for single cells on nanoridges: simple polarization with a flat cell front (Fig. 6c), and oscillating protrusions that travel along the nanoridges (Fig. 6d). Oscillating protrusions have been studied using previous phase-field models [62, 63]. However, here we reproduce the motion phenotypes without introducing the deformable substrates required in the previous model. In simulations of cell clusters on nanoridges, two significant effects arise. First, bidirectional guidance cues from the nanoridges promote long-distance guidance of cell clusters (Fig. 6e). When *α* is larger than 7.0 pN/*µ*m, individual cells and small groups break away from the main cluster. Second, the cells and the cluster elongate along the direction of the nanoridges (Fig. 6f), which is consistent with observations from experiments on epithelial cells and on *Dictyostelium discoideum* [64, 65]. These observations indicate that subcellular sensing of topography enables emergent collective mechanical responses. Increasing the strength of the nanoridge guidance increases the mean cluster aspect ratio from 1.0 to a plateau of approximately 1.3 (Fig. 6g). The only other parameter that controls cluster elongation is *α*. However, once a threshold of *α >*7.0 pN/*µ*m is surpassed, the cluster breaks up.

Figure 6h demonstrates that as the membrane tension increases, the cluster aspect ratio decreases from 1.35 to 1.0, indicating that the cluster loses its ability to elongate along the direction of the nanoridges. Therefore, the effectiveness of collective guidance is determined not only by subcellular sensing but is also dependent upon mechanical interactions among cells. Compliant cells with lower membrane tension are able to coordinate their internal texture sensing, causing the cluster as a whole to elongate. Stiffer cells, which also exhibit guided motion on nanoridges, are unable to organize collectively to elongate along the nanoridges. The cell-shape change that enables synchronization and mechanical waves in our model thus also facilitates collective texture sensing.

## II DISCUSSION

We have demonstrated that intracellular excitable dynamics, representing actin polymerization, generates emergent collective behavior, including group motion and large-scale mechanosensing. By incorporating mechanochemical waves and intracellular physical interactions, our model is able to produce synchronization, pulsation, collective rotation, and geometry sensing.

Large-scale mechanical waves have been the subject of recent experimental studies [16, 17, 49, 54, 55], yet the connection of these waves to intracellular mechanisms such as excitability remains unclear. Our results suggest that cellular excitable dynamics, when coupled mechanically through cell–cell interactions, is sufficient to produce coherent, tissue-scale mechanical waves. Our findings provide a minimal physical mechanism for tissue-wide wave propagation that does not require organism-scale chemical communication. Although long-range chemical signaling plays a vital role in many biological processes (e.g., ERK waves in wound healing [66] and cAMP signaling in *D. discoideum* [67]), our results show that mechanical coupling on its own is sufficient to enable coordination over large distances.

These emergent mechanical waves create position-dependent mechanochemical patterns across the tissue. On the largest spatial scale, mechanical waves reflect the global geometry of the multicellular system; for example, circular waves are observed in circular tissues, and plane waves are found in square confinement. At the local level, each cell experiences distinct oscillatory dynamics that depends on its position. For instance, boundary cells oscillate in the opposite direction to the bulk cells in circular cultures. Because the intracellular excitable system is responsive to these mechanical cues, the wave patterns provide a potential pathway by which positional information could influence cell phenotype.

We have shown that mechanical interactions among cells are required to produce collective motion in our model. If membrane tension is increased, synchronization is inhibited, and the system is no longer able to initiate collective rotations. The excitable network can also sense subcellular features, e.g., local nanoridges, that induce changes in excitability. If membrane tension is increased, cell clusters do not elongate on nanoridges, indicating the importance of mechanical interactions in collective behavior.

Our results indicate that coupled excitable dynamics plays a fundamental role in harnessing mechanical oscillations and waves for collective coordination. The mechanical wave patterns encode information about position within the group and the broader geometric context, whereas the excitable network responds directly to local nanotopography. These mechanisms create a framework in which positional and environmental information is available to individual cells through their internal dynamics. This conceptual framework not only reproduces experimentally observed behaviors, but also provides a physical explanation for how individual cells, with their limited sensing range, can contribute to coherent multicellular dynamics on the tissue scale.

In addition, the multicellular excitable phase-field framework contributes to an emerging class of communicating active-matter models [11, 50] by enabling long-range communication via mechanical waves and local signal processing through excitable dynamics. We propose that long-range mechanical communication and decision-making processes complement biochemical signaling, ensuring robust self-organization in biological systems.

Our work suggests that synchronization and mechanical waves are essential factors for organizing collective behavior and guidance. Recent studies have found that, in some cases, cancer metastasis occurs via clusters of cells undergoing collective migration [68]. The current consensus is that this collective behavior is dominated by leader–follower dynamics. However, we have demonstrated here that similar collective motion can emerge from mechanical interactions and synchronization among a group of cells with identical properties. Therefore, one way to disrupt pathological collective behavior may be to target the mechanical properties of cells that enable synchronization, such as membrane stiffness.

Several important extensions remain for future work. Our model is two-dimensional, and extension to three dimensions would introduce additional complexity, including out-of-plane deformations and cell layering, that could qualitatively alter wave propagation. Additionally, the confining geometries studied here support well-defined normal modes; in irregular confinement, the transition from ordered standing waves to disordered patterns is an open question. Our model uses simplified adhesion terms and does not account for dynamic adhesion remodeling or integrin-mediated mechanotransduction, which could introduce additional feedback between cell–cell interactions and intracellular excitability. Addressing these extensions would be useful for connecting the wave phenomena described here to more complex biological environments.

Finally, our finding of collective mechanical synchronization and sensing is particularly significant for systems in which synchronization is essential for proper function. Such synchrony can be imposed by external mechanical driving forces and suppressed by increasing membrane tension.

## III. METHODS

### A. Phase-field model with excitable network

The full multicellular interactions are given by

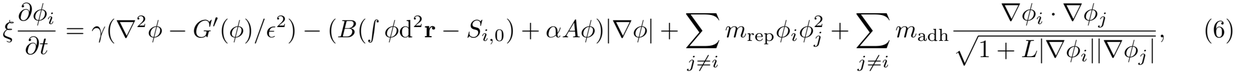

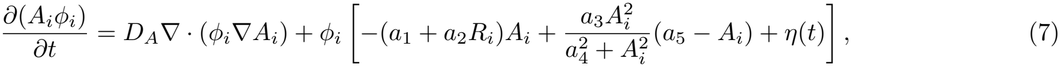

and

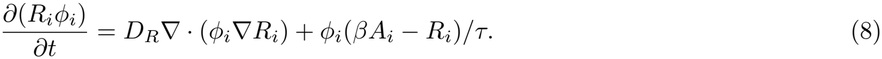

The membrane of the cell is represented by a phase-field order parameter *ϕ_i_*. The motility dynamics is implemented through a coupled activator–inhibitor network, with activator concentration *A* and inhibitor concentration *R*.

The dynamics of the boundary for a given cell *ϕ_i_* is given by Eqn. 6. The first term gives the membrane tension *γ* of a cell and is derived from the Ginzburg–Landau free energy. *G*(*ϕ*) is a double-well potential given by

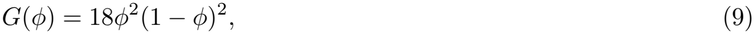

and prevents the cell from splitting apart. There is a soft area constraint given by *B*(∫*ϕ*dV−*S*_0_), where *S_i,0_* is the initial area of cell *i*.

The key interaction between intracellular dynamics and cell mechanics occurs through the coupling of the activator to the cell boundary through the term *αAϕ*. Regions of high activator concentration promote local protrusion by modifying the cell’s active force term in Eq. (6). In effect, this coupling allows localized actin activity to generate deformations and motility, creating a feedback loop in which internal signaling controls cell shape, and changes in shape influence local actin dynamics.

We introduce multicellular interactions through established interaction terms. The repulsion force term is the standard square term used in earlier studies [27–29, 69]. The adhesion term is also of the standard form, but we use a regularization term that was initially introduced by Löber *et al.* [29] to add stability to regions with high gradients. Forms of these interactions that are more physically realistic have also been studied previously [27]. However, there are many different possible choices for other cell types. We chose to use a generic model that could be extended in future studies.

Eqs. (7) and (8) constitute a non-equilibrium system that is driven by excitable dynamics. This implementation of excitability is widely used to model actin polymerization via signaling networks [30, 31], and a similar scheme was previously integrated into a single-cell phase-field model by Cao *et al.* [39]. To restrict the chemical signal to the cell’s interior, we solve the dynamical system for *A_i_ϕ_i_* and *R_i_ϕ_i_*. The first terms on the right-hand side of the equation allow for diffusion with no flux across the cell boundary. The remaining terms in Eqs. (7) and (8) are chosen in agreement with prior models of actin regulatory proteins [31].

For the ridge simulations, we introduced a square perturbation to the activation rate *a*_3_ via

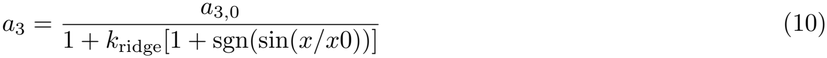

The default model parameters are listed in Table I.

**TABLE 1.**
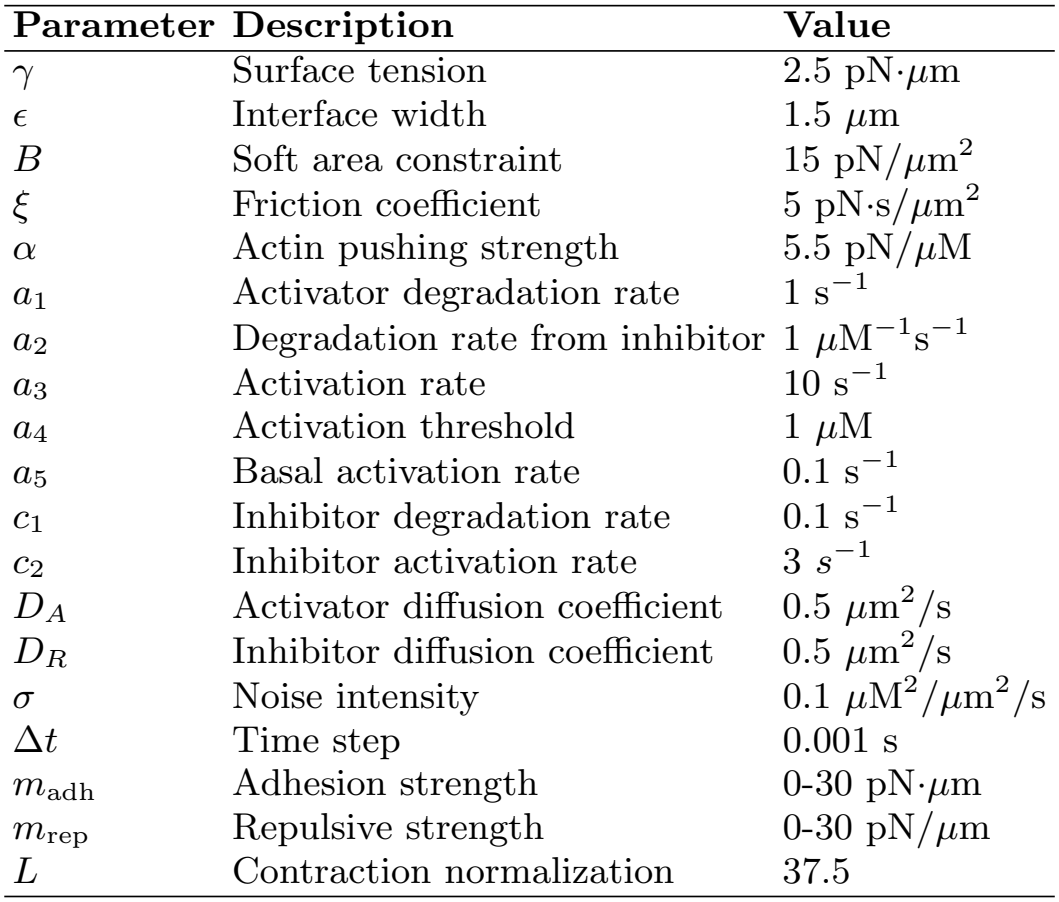
Default Model Parameters.

| **Parameter** | **Description** | **Value** |
|---|---|---|
| *γ* | Surface tension | 2.5 pN·*μ*m |
| *ϵ* | Interface width | 1.5 *μ*m |
| *B* | Soft area constraint | 15 pN/*μ*m<sup>2</sup> |
| *ξ* | Friction coefficient | 5 pN·s/*μ*m<sup>2</sup> |
| *α* | Actin pushing strength | 5.5 pN/*μ*M |
| *a*<sub>1</sub> | Activator degradation rate | 1 s<sup>−1</sup> |
| *a*<sub>2</sub> | Degradation rate from inhibitor | 1 *μ*M<sup>−1</sup>s<sup>−1</sup> |
| *a*<sub>3</sub> | Activation rate | 10 s<sup>−1</sup> |
| *a*<sub>4</sub> | Activation threshold | 1 *μ*M |
| *a*<sub>5</sub> | Basal activation rate | 0.1 s<sup>−1</sup> |
| *c*<sub>1</sub> | Inhibitor degradation rate | 0.1 s<sup>−1</sup> |
| *c*<sub>2</sub> | Inhibitor activation rate | 3 *s*<sup>−1</sup> |
| *D*<sub>*A*</sub> | Activator diffusion coefficient | 0.5 *μ*m<sup>2</sup>/s |
| *D*<sub>*R*</sub> | Inhibitor diffusion coefficient | 0.5 *μ*m<sup>2</sup>/s |
| *σ* | Noise intensity | 0.1 *μ*M<sup>2</sup>/*μ*m<sup>2</sup>/s |
| Δ*t* | Time step | 0.001 s |
| *m*<sub>adh</sub> | Adhesion strength | 0-30 pN·*μ*m |
| *m*<sub>rep</sub> | Repulsive strength | 0-30 pN/*μ*m |
| *L* | Contraction normalization | 37.5 |

### B. Kuramoto order parameter

We use the local Kuramoto order parameter,

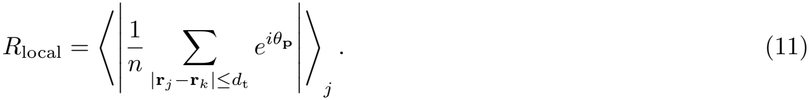

Here *θ***_p_** is the angle of the polarization vector that points from the cell c.o.m. to the activator c.o.m. and *d*_t_ is the cutoff distance beyond which cells are not compared. *R*_local_ = 1 when local cells have completely aligned polarization vectors and *R*_local_ = 0 when there are uniformly distributed polarization vectors.

For confluent cell sheets, we chose *d*_t_ to be twice the radius of the cell to account only for the nearest neighbors. However, changing this parameter to include a greater number of surrounding cells does not change the results substantially. The most extreme case is *d*_t_ →∞, which retrieves the classic Kuramoto order parameter. In this situation, we only achieve high values of *R*_local_ for globally synchronized cases.

### C. Rotational order parameter

To quantify collective rotations, we used the rotational order parameter given by

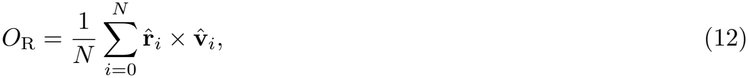

where 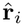 is the unit vector pointing from the center of the confinement to the cell’s c.o.m. and 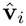 is the unit vector pointing in the direction of the cell’s *v*_c.o.m._. *O*_R_ ∈ [−1, 1] gives the degree of collective rotation. *O*_R_ = 1 (−1) corresponds to states in which all cells are traveling CCW (CW) around the confinement. *O*_R_ = 0 corresponds to random motion.

## Conflicts of Interest Contribution Statement

W.L. and I.A. designed the study and edited the manuscript; J.T.F. advised on study design and edited the manuscript; C.H. designed and carried out the simulations.

## Code availability

code used to produce the results in this paper is available at https://github.com/coreyjherr/excitable-phase-field.

