## Supplemental Information for "Multiscale sensing and synchronization with excitable mechanochemical waves"

### Supplementary Information

December 8, 2026

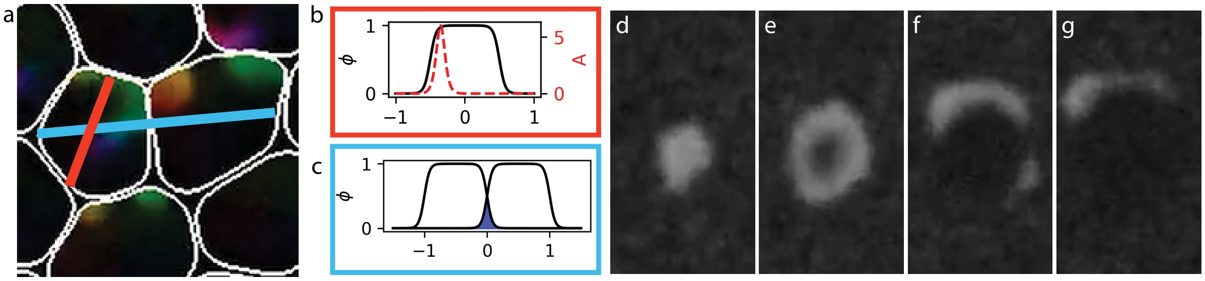


Figure 1: Multi-cell phase field model driven by excitable waves. **a** Zoomed in region depicting two cells interacting. The white line denotes the cell boundary while the color field shows the activator concentration. **b** Profile of the phase field order parameter $\phi$ and the activator $A$ inside one cell. The region of space measured is indicated by the red line in **a**. **c** Profile of the interaction between two cells along the blue line in **a**. The interaction region is shown by the shaded blue area where the two curves overlap. **d-f** Plotting the activator $A$ over time shows how waves propagate within the system.

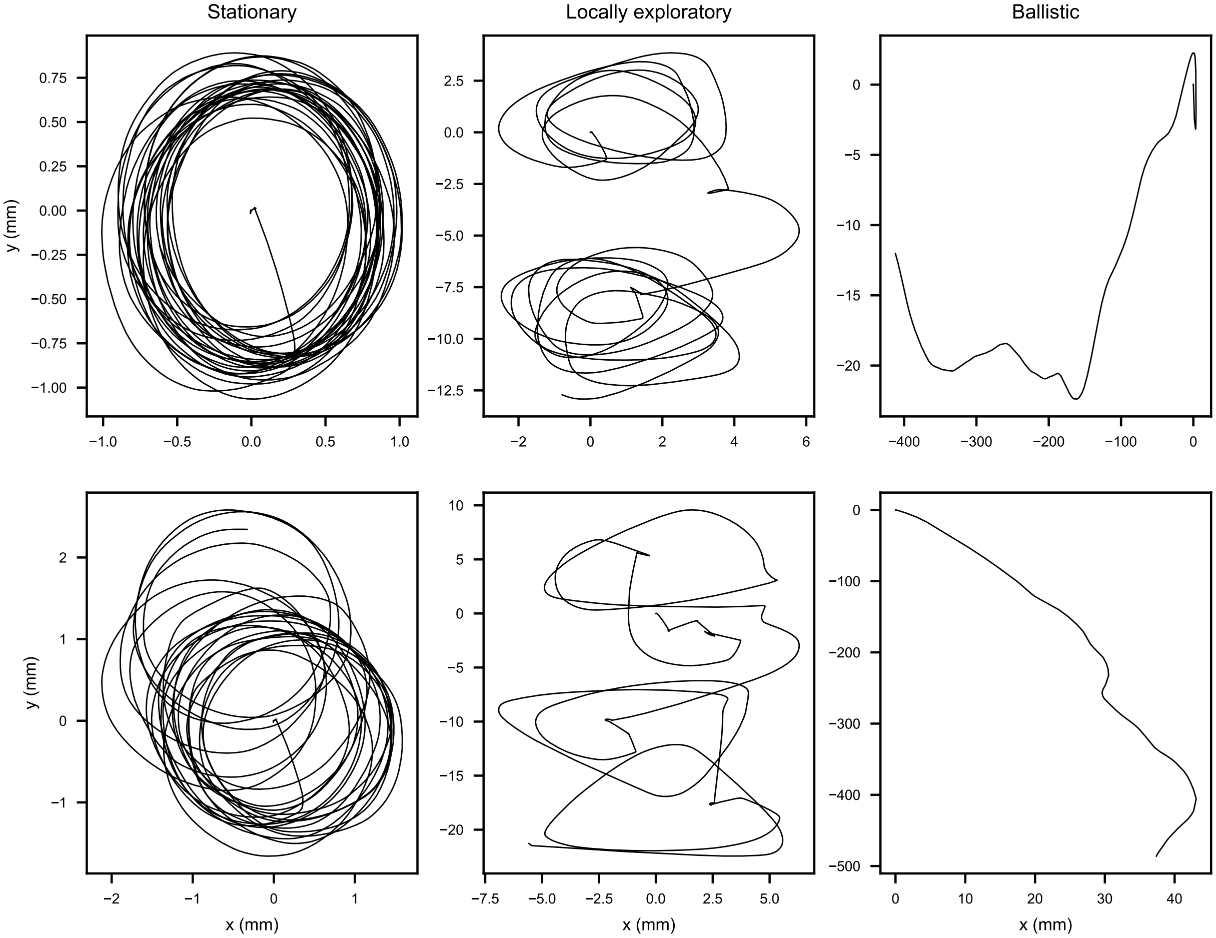


Figure 2: Sample trajectories of the center-of-mass for single cell systems. By varying $\alpha$ we can go from stationary, to locally exploratory, and finally to ballistic trajectories. **Left** Stationary states support short term oscillations on the order of 0.1 $\mu$m. **Middle** Locally exploratory states show short term oscillations followed by longer distance transient motion on the scale of 2-5 $\mu$m. **Right** The ballistic state shows long range transits of over 100 $\mu$m.

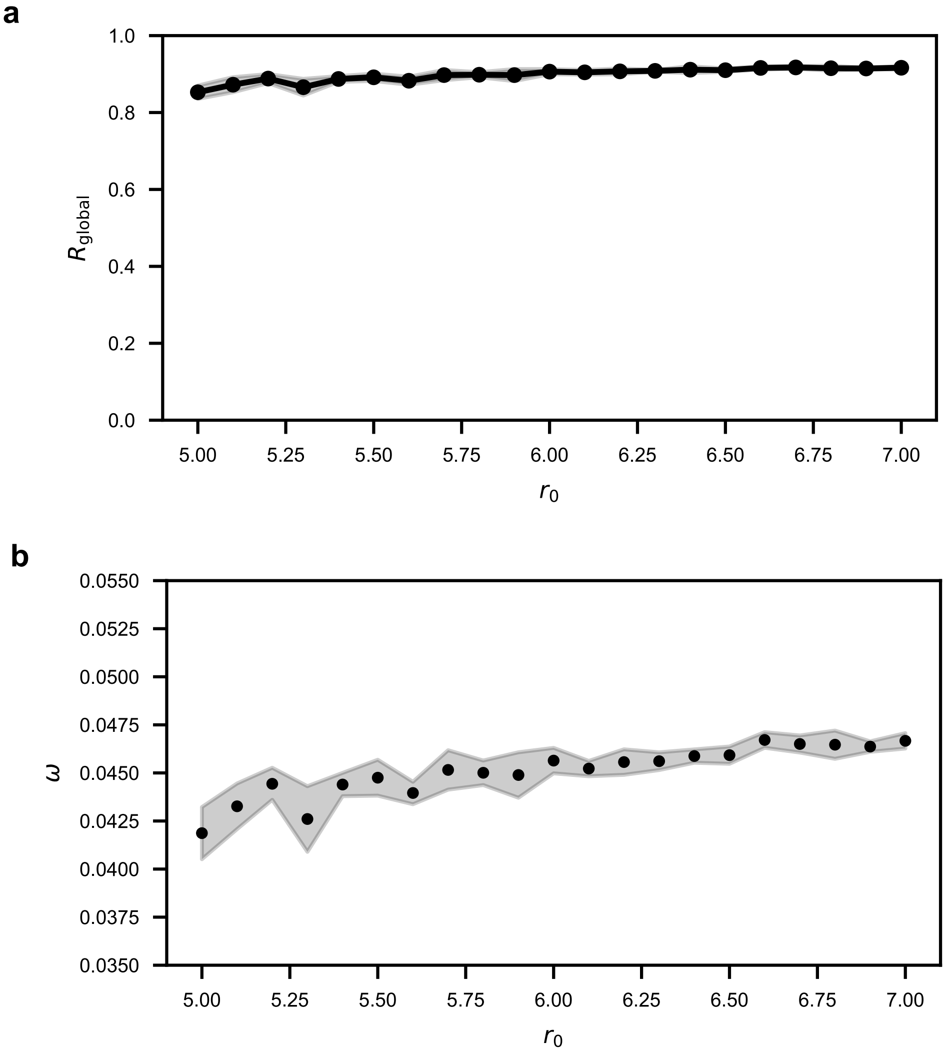


Figure 3: Synchronization is size independent. **a** The system is globally synchronized egardless of cell radius $r_0$, evidenced by the high value of $R_{\text{global}}$. **b** The angular frequency of oscillation $\omega$ increases slighty over the same range of radii.

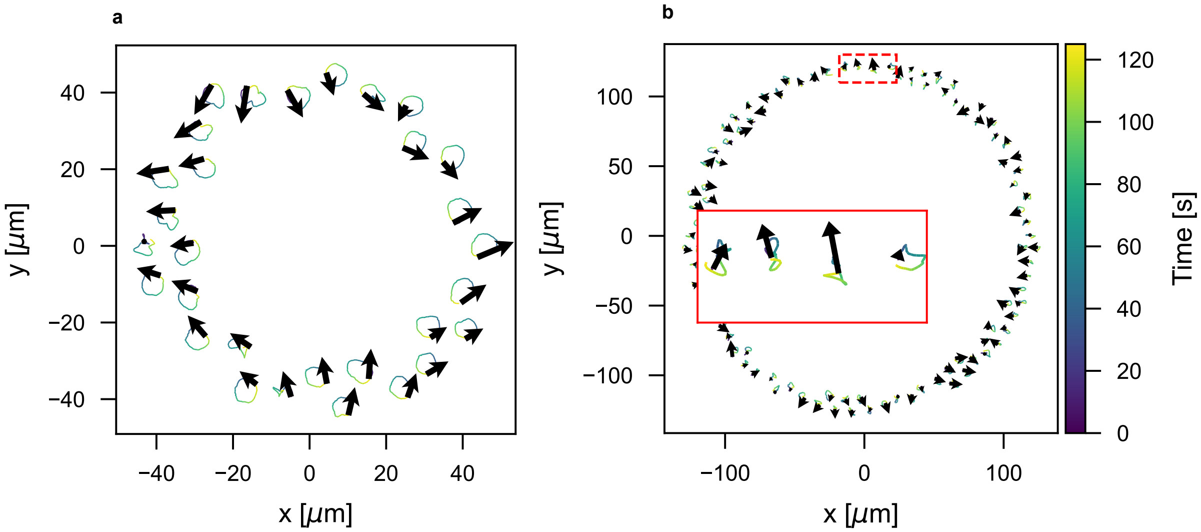


Figure 4: Oscillation direction depends on cell position. **a,b** Plots of the activator center-of-mass, colored by the time point. The initial polarization is indicated with a black arrow. **a** In the bulk, the trajectories are smooth and travel in the counterclockwise direction. **b** At the boundary, the trajectories are more chaotic, but they are still periodic in the clockwise direction. The inset highlighted in red shows a zoomed in region of the boundary.
